# Effective targeting of Myc in pancreatic cancer with the combination of BET and MNK inhibitors

**DOI:** 10.64898/2026.12.09.772646

**Authors:** Thao D. Pham, Jeffrey H. Becker, Apurba Majumder, Ben Ponvilawan, Christina Spaulding, Dominik Nahotko, Elspeth M. Beauchamp, Alejandra M. Marinelarena, Leonidas C. Platanias, Hidayatullah G. Munshi

## Abstract

The Myc oncogene is a central driver of tumor development and progression. Although bromo- and extra-terminal (BET) domain inhibitors were initially developed to suppress Myc transcription, they have failed to demonstrate single-agent efficacy as cancer cells continue to activate compensatory mechanisms to maintain Myc protein levels. In this study, we identify a translational mechanism mediated by the Mnk2-eIF4E axis that can limit the efficacy of BET inhibitors in pancreatic ductal adenocarcinoma (PDAC). We show that Mnk2 deficiency lowers baseline Myc protein levels and enhances response to BET inhibitors in vitro and in vivo. Mechanistically, our data show that Mnk2-deficient cells are defective in Myc mRNA translation, which reduces protein output and lowers the Myc survival threshold. Titrated Myc knockdown demonstrated that apoptosis occurs only when Myc levels fall below a critical threshold, and ectopic expression of Myc rescued Mnk2-deficient cells from BET inhibitor effects. These findings suggest that effective targeting of Myc can induce apoptosis in PDAC and can be achieved by co-targeting its translation and transcription. As a proof-of-concept, we show that combined MNK and BET inhibition suppresses Myc levels and induces apoptosis in the autochthonous KPC mouse model and in PDAC models with acquired resistance to the pan-RAS inhibitor daraxonrasib. Collectively, this study provides a mechanistic rationale for the clinical development of combinations of BET and MNK inhibitors to target Myc in PDAC

## Introduction

Myc is one of the most amplified genes in human cancer and a key driver of tumor development and progression (*1–3*). In pancreatic ductal adenocarcinoma (PDAC), numerous reports have demonstrated that Myc is a critical downstream mediator of KRAS-driven growth (*4–7*). In addition, Myc also mediates resistance to cancer therapies (*8–10*). Increased Myc expression has recently been identified in clinical samples with reduced sensitivity to KRAS inhibitors (*11, 12*). As a result, effective Myc targeting has been an area of active research.

The bromo- and extra-terminal (BET) domain proteins are positive regulators of Myc transcription (*13–16*). BET proteins associate with acetylated histones and facilitate transcriptional activation (*17, 18*). Subsequently, the development of BET inhibitors, designed to disrupt the interaction between BET proteins and acetylated histones, has presented a promising therapeutic avenue for targeting Myc and Myc-driven cancers (*13–15*). However, the efficacy of BET inhibitors as single-agent has been limited, as cancer cells can activate alternative pathways to maintain Myc levels in response to transcription disruption.

Myc levels are tightly regulated at both the transcriptional and translational levels, for example through cap-dependent translation. This process is initiated by the formation of the eIF4F complex, where the rate-limiting step is the availability of the cap-binding protein eIF4E (*19*). Phosphorylation of eIF4E at Ser209, mediated solely by the mitogen-activated protein kinase-interacting kinases 1/2 (MNK1/2), induces a conformational change that increases its affinity for the mRNA cap (*20, 21*). While this phosphorylation event is not required for global protein synthesis, it is essential for the translation of a subset of mRNAs with highly structured 5’ UTRs, including *Myc* mRNA (*22–24*). We previously reported that BET inhibitor treatment induces MNK-mediated eIF4E phosphorylation (*25*), suggesting that cancer cells may activate this translational machinery to maintain a pool of these proteins when their transcription is disrupted by BET inhibitors. The extent to which MNK-mediated Myc translation affects response to BET inhibitors is unknown.

In this work, we report that PDAC cells deficient in Mnk2 exhibit increased sensitivity to BET inhibitor-induced apoptosis *in vitro* and *in vivo*. Mechanistically, we demonstrate that these cells have low baseline Myc levels due to impaired translation, making them vulnerable to further Myc suppression by BET inhibitors. Collectively, our data suggest that Myc can be effectively targeted by simultaneously inhibiting its transcription and translation. As a proof-of-concept, we show that co-targeting of BET and MNK proteins is effective in suppressing Myc and inducing apoptosis in the autochthonous KPC mouse model and in PDAC models with acquired resistance to the pan-RAS inhibitor daraxonrasib.

## Results

### Loss of Mnk2 confers increased sensitivity to BET inhibitors

Since there are functional differences between Mnk1 and Mnk2, with Mnk2 exhibiting constitutive kinase activity while Mnk1 is activated following stimulation (*20*), we first evaluated their relative contribution in mediating the response to BET inhibitors in PDAC. We generated CRISPR-guided Mnk1 or Mnk2 knockouts in the KPC cell lines 2138 and 344 (**Fig. 1A**), confirmed by qRT-PCR and western blotting (**Figs. 1B and 1C**). When implanted in mice, Mnk1- and Mnk2-deficient cells formed tumors at a slower rate than the control cells (**Figs. 1D and 1F**). When these tumors were treated with the BET inhibitor JQ1, the tumors established from Mnk2-deficient cells were significantly attenuated (**Figs. 1D** and **1F**). Following JQ1 treatment, the Mnk2- tumors exhibited increased cell death (**Figs. 1E** and **1G**), with minimal effects on cell proliferation (**Supplemental Fig. S1**).

**Figure 1.**
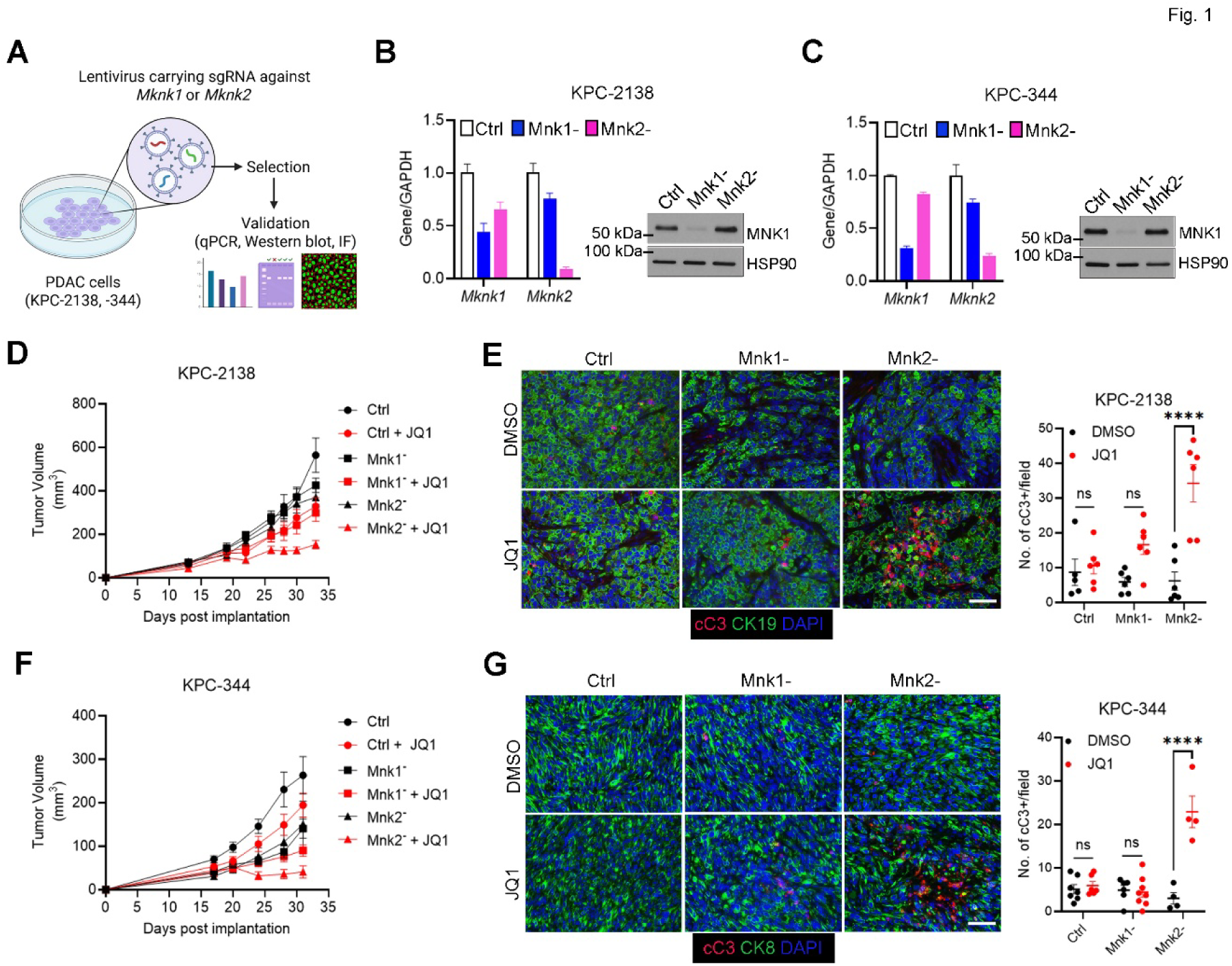
Loss of Mnk2 confers increased sensitivity to BET inhibition *in vivo*. **A.** Generation of mouse PDAC cells (KPC-2138, KPC-344) deficient in Mnk1 or Mnk2 using CRISPR-guided knockdown. Created in http://BioRender.com. **B, C.** Control (Ctrl), Mnk1- or Mnk2-deficient PDAC cells (KPC-2138, KPC-344) were evaluated for Mnk1 and Mnk2 expression by qRT-PCR. Error bars ± SD. Data are representative of at least three biological replicates. Mnk1 expression was evaluated by western blotting. HSP90 was used as a loading control. Blot is representative of at least three biological replicates. **D, F.** Control (Ctrl), Mnk1-, and Mnk2-deficient mouse PDAC cells were implanted in C57BL/6J mice. Established tumors were treated with vehicle control or the BET inhibitor JQ1 (50 mg/kg, daily). Tumor size was measured 2-3 times/week by caliper, and tumor volume was calculated using the formula V = (W**^2^** × L)/2. Error bars ± SEM from 8-10 tumors. **E, G.** At the endpoint, tumors were collected and evaluated for tumor cell apoptosis by co-staining for cleaved caspase 3 (cC3) and cytokeratin 19 (CK19) or cytokeratin 8 (CK8). Scale bar 100 µm. The number of cC3+ cells was analyzed by ImageJ. Error bars ± SEM. Two-way ANOVA. ****, p<0.0001 ns, non-significant.

We next evaluated the effects of Mnk1 and Mnk2 loss on response to BET inhibitors in vitro. As in our animal studies, only the Mnk2-deficient cells demonstrated increased apoptosis following treatment with the BET inhibitors JQ1 and OTX015 (**Figs. 2A-2D**), whereas their effects on cellular proliferation, as demonstrated by cell cycle analysis, were modest (**Fig. 2E**).

**Figure 2.**
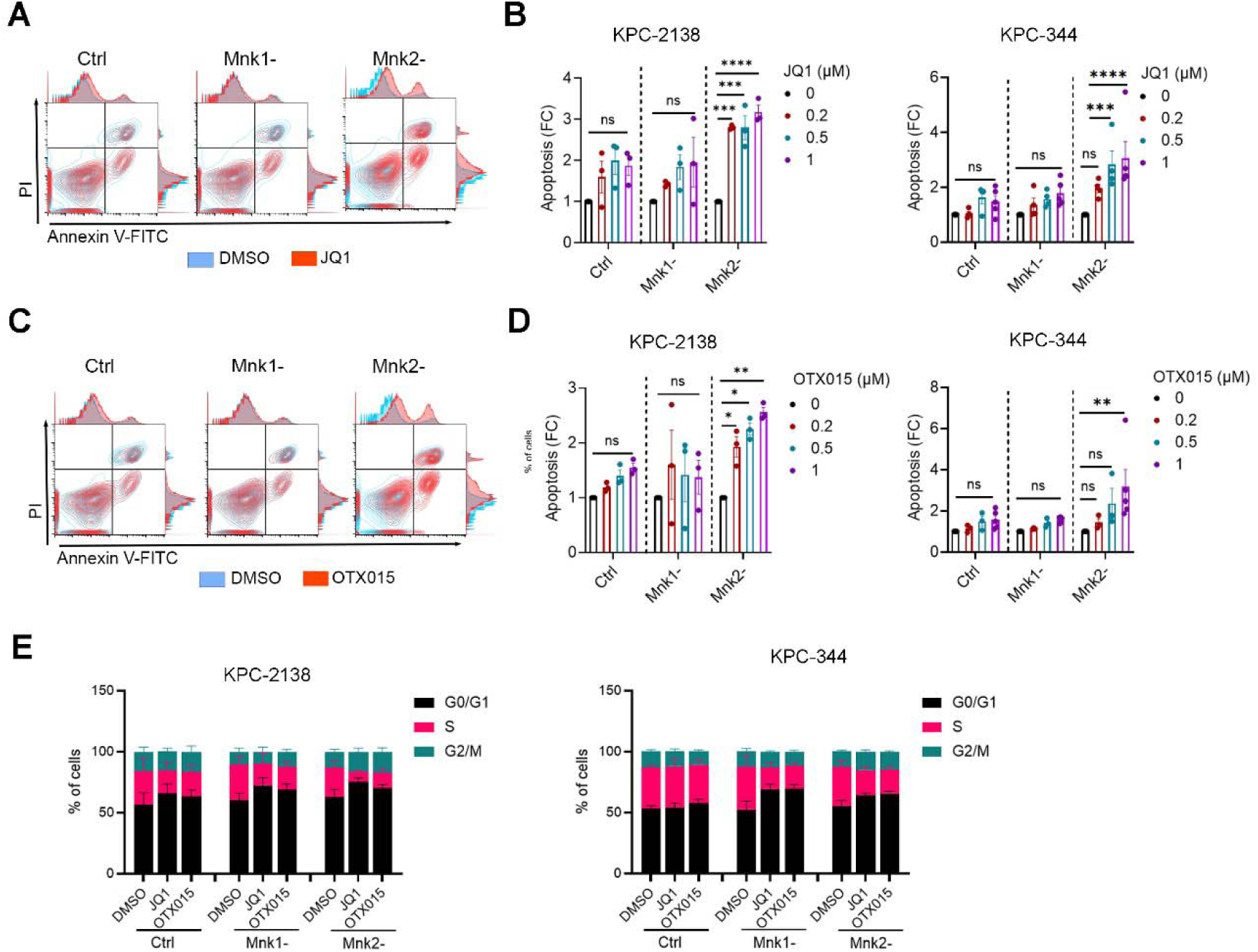
Loss of Mnk2 confers sensitivity to BET inhibition *in vitro*. **A, B.** Control, Mnk1-, and Mnk2-deficient mouse PDAC cells (KPC-2138, KPC-344) were treated with increasing doses of JQ1. After 24 hours, cells were collected and evaluated for apoptosis by Annexin V/PI staining. Error bars ± SEM. One-way ANOVA, followed by Tukey’s multiple comparison test. ***, p<0.001 ****, p<0.0001 ns, non-significant. **C, D.** Control, Mnk1-, and Mnk2-deficient mouse PDAC cells were treated with increasing doses of OTX015. After 24 hours, cells were collected and evaluated for apoptosis by Annexin V/PI staining. Error bars ± SEM. One-way ANOVA, followed by Tukey’s multiple comparison test. *, p<0.05 **, p<0.01 ns, non-significant. **E.** Control, Mnk1-, and Mnk2-deficient mouse PDAC cells were treated with DMSO, JQ1 (1 µM), or OTX015 (1µM). After 24 hours, cells were collected and evaluated for cell cycle progression by PI staining. Error bars ± SEM.

### Suppressed Myc translation renders Mnk2-deficient cells susceptible to BET inhibition

Unlike Mnk1, Mnk2 mediates constitutive, rather than inducible, phosphorylation of the translation initiation factor eIF4E (*20*). We next evaluated the effects of Mnk1 and Mnk2 loss on eIF4E phosphorylation levels in PDAC. We found that Mnk2-deficient cells express lower levels of p-eIF4E than control and Mnk1-deficient cells (**Fig. 3A**). As eIF4E phosphorylation is critical for the translation of specific oncogenic mRNAs (*19*), we next examined the expression of select proteins (Hmga2, Fosl1, and Myc) that we previously reported to play a role in the response to BET inhibitors (*26, 27*). We found that Myc protein, but not Hmga2 or Fosl1, was consistently reduced in Mnk2-deficient cells (**Fig. 3B**). Since *Myc* mRNA levels were not attenuated in Mnk2-deficient cells (**Fig. 3C**), the data suggest some defect in *Myc* mRNA translation following Mnk2 loss.

**Fig. 3.**
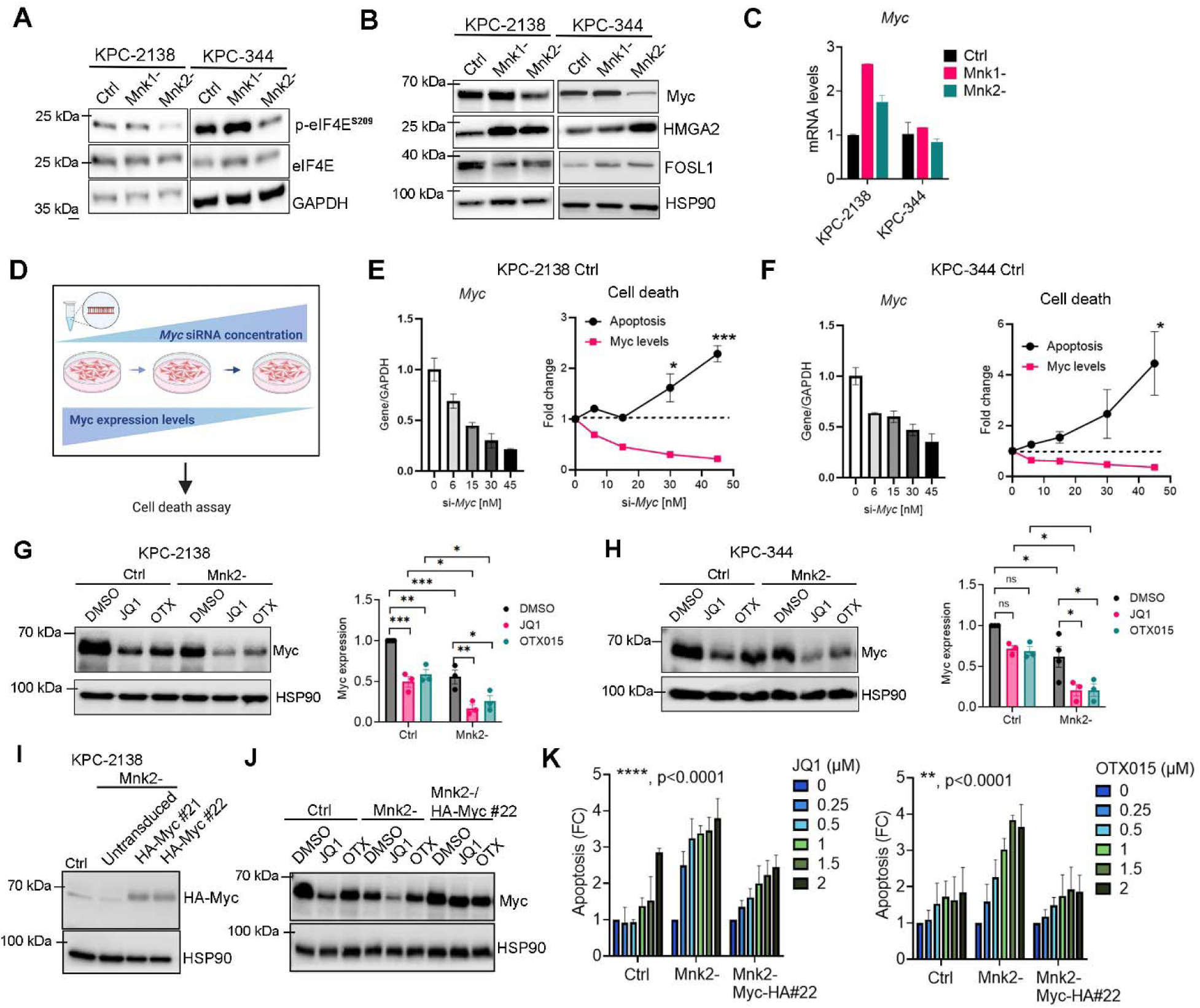
Suppressed *Myc* translation renders Mnk2-deficient cells susceptible to BET inhibition. **A.** Control, Mnk1-, and Mnk2-deficient mouse PDAC cells (KPC-2138, KPC-344) were evaluated for p-eIF4E**^S209^** expression by western blotting. Gapdh was used as a loading control. Blot is representative of at least three biological replicates. **B.** Control, Mnk1-, and Mnk2-deficient PDAC cells were evaluated for Myc, Hmga2, and Fosl1 expression by western blotting. HSP90 was used as a loading control. Blot is representative of at least three biological replicates. **C.** Control, Mnk1-, and Mnk2-deficient mouse PDAC cells were evaluated for *Myc* transcript levels by qRT-PCR. Error bars ± SD. Data are representative of at least three biological replicates. **D-F.** Control (KPC-2138, KPC-344) cells were transfected with increasing doses of *Myc* siRNAs. After 24 hours, *Myc* transcript levels were measured by qRT-PCR, and cell death was evaluated by Annexin V/PI staining. The schema was created in http://BioRender.com. Error bars ± SEM. One-way ANOVA, followed by Tukey’s multiple comparison tests. *, p<0.05 ***, p<0.001. **G, H.** Control and Mnk2-deficient mouse PDAC cells were treated with vehicle control (DMSO), JQ1 (1 µM), or OTX015 (OTX, 1 µM). After 24 hours, cells were evaluated for Myc expression by western blotting. HSP90 was used as a loading control. Blots are representative of at least three biological replicates. Densitometry analysis was performed to quantify Myc expression following treatment with BET inhibitors. Error bars ± SEM. Two-way ANOVA, followed by Tukey’s multiple comparison tests. *, p<0.05 **, p<0.01 ***, p<0.001 ns, non-significant. **I-K.** Mnk2-deficient KPC-2138 cells were transduced with an HA-Myc vector. Following selection, selected clones were screened for successful incorporation by western blotting using an HA-tag antibody (*I*). Control (Ctrl), Mnk2-deficient, and Myc-transduced Mnk2-deficient KPC-2138 cells were treated with vehicle control (DMSO), JQ1 (1 µM), or OTX015 (OTX, 1 µM). After 24 hours, cells were evaluated for Myc expression by western blotting. HSP90 was used as a loading control (*J*). Control (Ctrl), Mnk2-deficient, and Myc-transduced Mnk2-deficient KPC-2138 cells were treated with vehicle control (DMSO), increasing doses of JQ1, or increasing doses of OTX015. After 24 hours, cell death was evaluated by Annexin V/PI staining. Error bars ± SEM. Two-way ANOVA (*K*).

We hypothesized that low baseline Myc levels in Mnk2-deficient cells lower the survival threshold in response to further Myc suppression. To demonstrate that Myc levels must be suppressed below a survival threshold to induce apoptosis, we transfected PDAC cells with increasing concentrations of Myc siRNAs (**Fig. 3D**). We show that apoptosis was induced only when Myc levels were adequately suppressed (**Figs. 3E** and **3F**). In contrast, we did not observe a threshold-dependent suppression of Hmga2 or Fosl1 to induce cell death **(Supplemental Fig. S2**). We next evaluated the effects of BET inhibitors on Myc levels in the control and Mnk2-deficient PDAC. As expected, JQ1 and OTX015 decreased Myc protein levels both in the control and Mnk2-deficient cells, with the effect notably more pronounced in the Mnk2-deficient cells (**Figs. 3G** and **3H**). Importantly, ectopic expression of Myc in Mnk2-deficient cells was sufficient to attenuate the apoptosis-inducing effects of BET inhibitors (**Figs. 3I-K**).

Altogether, these results suggest that loss of Mnk2 impairs Myc translation, leading to low baseline Myc levels and increased sensitivity to further Myc suppression by BET inhibitors.

### Targeting Myc with the combination of BET and MNK inhibitors induces apoptosis in the autochthonous KPC mouse model

We next tested the combination of the BET inhibitor OTX015 and the MNK inhibitor eFT508 (Tomivosertib) in the well-established spontaneous KPC mouse model. While the KPC model faithfully recapitulates important features of human PDAC tumors, the stochastic nature of tumor initiation and progression, with tumor onset ranging from 10 to 16 weeks or even longer, presents a challenge to conducting therapeutic studies (*28*). To ensure uniform tumor establishment and histology before enrollment, we treated 12-14-week-old KPC mice with cerulein for 1 week to induce low-grade inflammation, followed by a two-week recovery period (**Fig. 4A**). This ‘synchronization protocol’ resulted in a largely uniform tumor histology before treatment was initiated (**Fig. 4B**).

**Figure 4.**
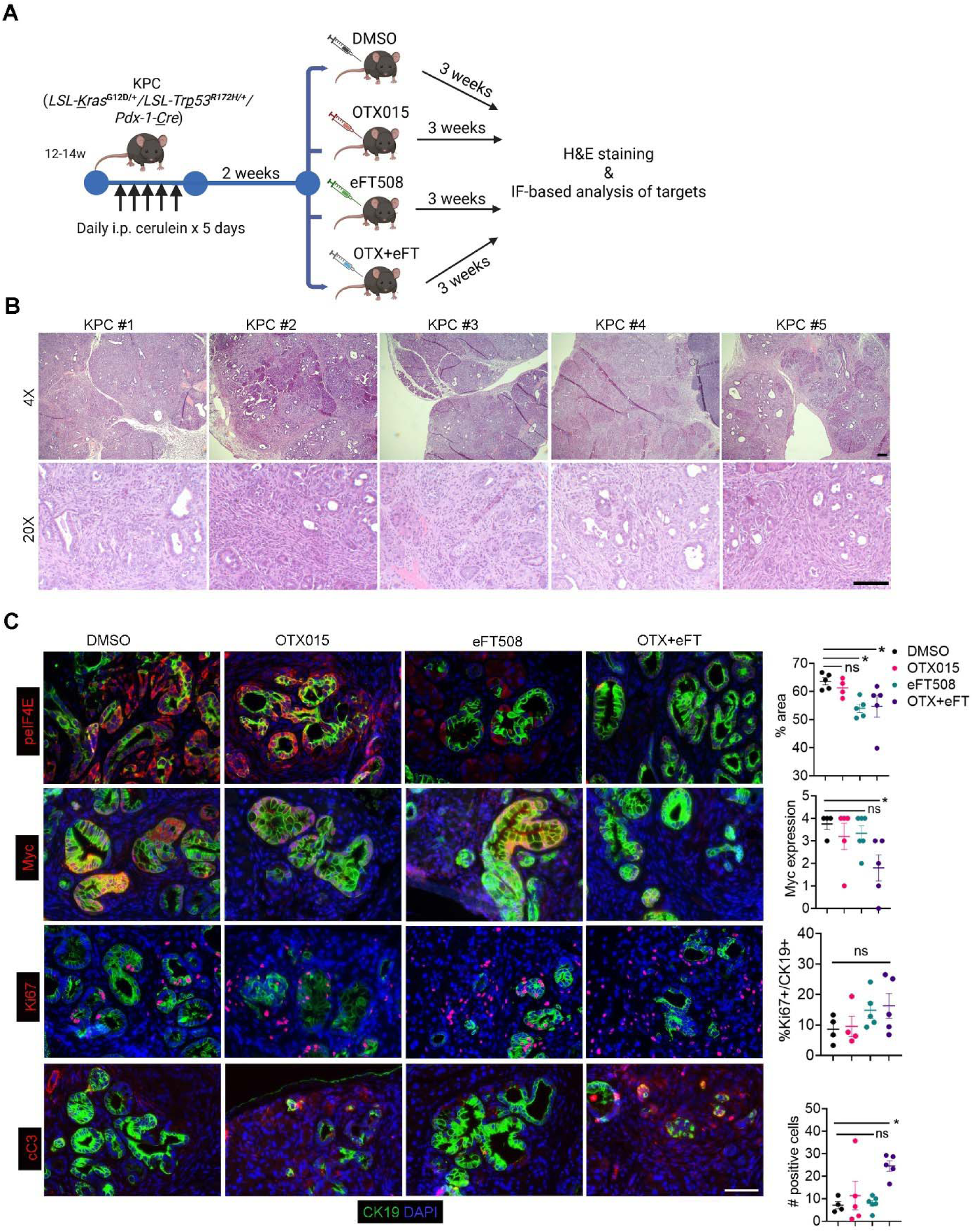
MNK inhibitor eFT508 enhances OTX015-induced suppression of Myc levels in the KPC mouse model. **A.** Schema for the synchronization protocol applied to the KPC mice. At approximately 12-14 weeks of age, KPC mice were treated daily with cerulein (250 µg/kg, daily) for one week, followed by two weeks of recovery. Mice were then randomized and treated with vehicle control (DMSO), the BET inhibitor OTX015, the MNK inhibitor eFT508, or the combination of OTX015 and eFT508 for 3 weeks. Created in http://BioRender.com. **B.** Representative H&E pictures from a cohort of cerulein-treated KPC mice at the time of randomization. Scale bar, 100 µm. **C.** KPC mice were randomized and treated with vehicle control (DMSO), OTX015 (25 mg/kg, daily), eFT508 (1 mg/kg, daily), or the combination of OTX015 and eFT508 for three weeks. At the endpoint, tumors were collected and analyzed by the immunofluorescence staining for peIF4E, Myc, Ki67, and cleaved caspase-3 (cC3). Tumors were also co-stained with CK19 and counterstained by DAPI. The overall peIF4E and Myc positivity and the number of cells positive for cleaved caspase-3 and Ki67 were quantified using ImageJ. One-way ANOVA, followed by Tukey’s multiple comparison tests. *, p<0.05 ns, non-significant.

Following the synchronization protocol, KPC mice were randomized and treated with DMSO, OTX015, eFT508, or the combination of OTX015 and eFT508. As expected, treatment with eFT508 reduced eIF4E phosphorylation in tumor tissues (**Fig. 4C**). Consistent with our *in vitro* data, while OTX015 alone reduced Myc levels, the combination of OTX015 and eFT508 was more effective at decreasing Myc protein. Correspondingly, tumors treated with the combination treatment showed increased tumor cell death compared to single-agent treatment with either OTX015 or eFT508 (**Fig. 4C**).

### Targeting Myc using the combination of BET and MNK inhibitors induces apoptosis in PDAC cells with acquired resistance to the pan-RAS inhibitor daraxonrasib

Myc amplification has been reported in murine and clinical samples with acquired resistance to RAS inhibitors, including the FDA-approved pan-RAS inhibitor RMC-6236 (daraxonrasib) (*11, 12, 29, 30*). To evaluate the efficacy of targeting Myc using combined BET and MNK inhibitors in this resistant model, we first generated mouse PDAC cell lines (KPC-2138, KPC-3213) resistant to RMC-6236 by treating the cells with increasing concentration until cells (KPC-2138-R, KPC-3213-R) were able to proliferate in at least 1 µM concentration of RMC-6236 (**Fig. 5A**). When treated with RMC-6236, KPC-2138-R and KPC-3213-R exhibited significant resistance to pERK attenuation and apoptosis compared to the corresponding parental cells (**Figs. 5B** and **5C** and **Supplemental Figs. S3A and S3B**).

**Figure 5.**
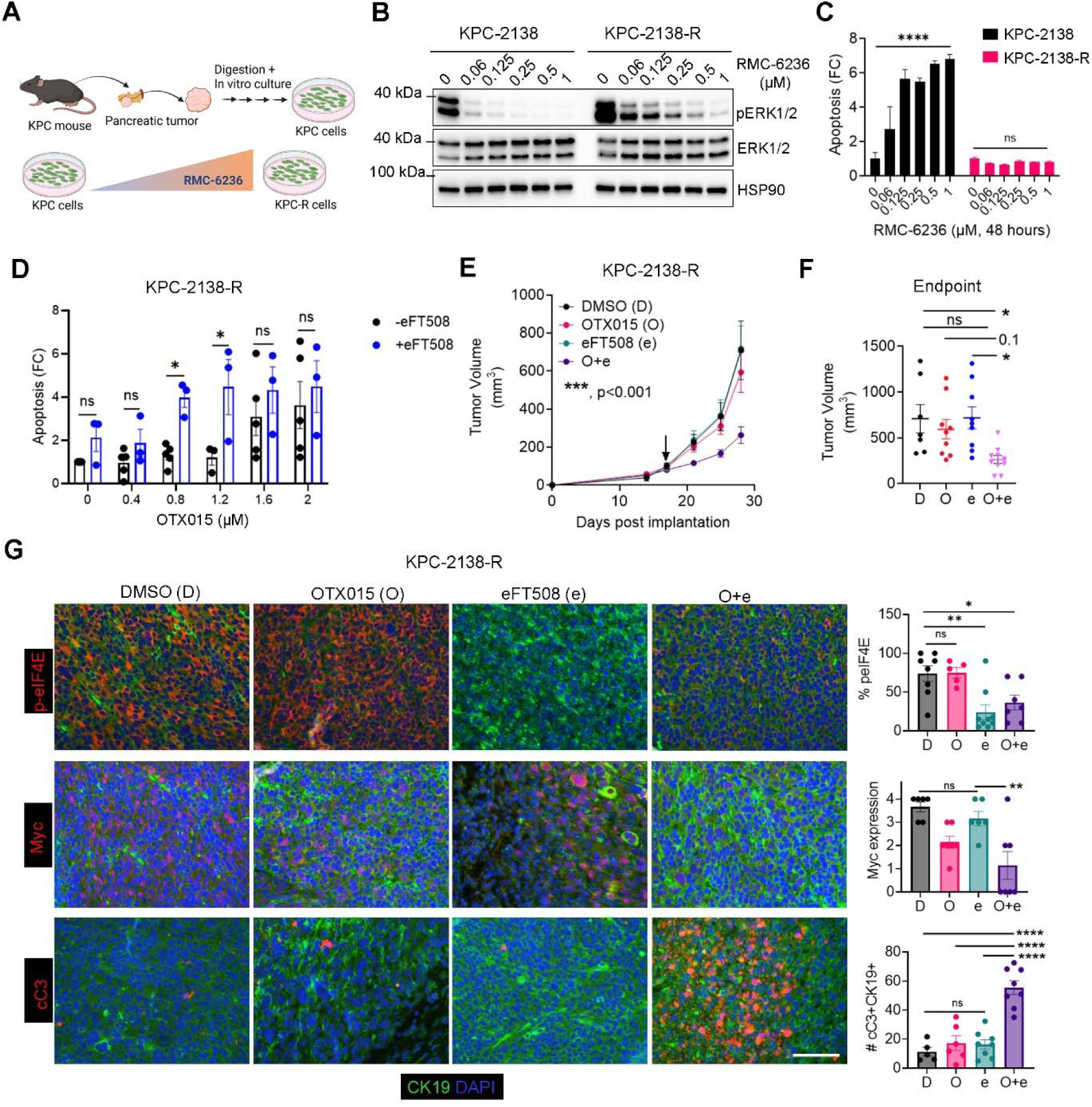
Combination of eFT508 and OTX015 suppresses Myc levels and controls tumor growth in RMC-6236-resistant PDAC cells. **A.** Generation of RMC-6236-resistant PDAC cells. Mouse KPC cells were continuously cultured in increasing doses of RMC-6236 until stable clones (KPC-R) were obtained. Created in http://BioRender.com. **B, C.** Parental (KPC-2138) and the corresponding RMC-resistant cells (KPC-2138-R) were treated with increasing doses of RMC-6236. After 48 hours, cells were collected and analyzed for pERK expression levels by western blotting (*B*) or cell death by Annexin V/PI staining (*C*). Cell death was normalized to the vehicle-treated cells. Error bars ± SD. Data are representative of at least three biological replicates. One-way ANOVA, followed by Tukey’s multiple comparison tests. *, p<0.05 **, p<0.01 ****, p<0.0001 ns, non-significant. **D.** Resistant cells KPC-2138-R were treated with increasing doses of OTX015 in the presence of eFT508 (0.1 µM) for 24 hours. Cell death was evaluated by Annexin V/PI staining. Error bars ± SEM. Two-way ANOVA, followed by multiple comparison tests. *, p<0.05 ns, non-significant. **E-F.** Tumors established from KPC-2138-R cells were treated with vehicle control (DMSO, D), OTX015 (25 mg/kg, daily, O), eFT508 (1 mg/kg, daily, e), or the combination of OTX015 and eFT508 (O+e). Tumor size was measured 2-3 times/week by caliper, and tumor volume was calculated using the formula V = (W**^2^** × L)/2. Error bars ± SEM from 8-10 tumors. Two-way ANOVA (*E*). Tumor volume at endpoint was evaluated. One-way ANOVA, followed by Tukey’s multiple comparison tests. *, p<0.05 ns, non-significant (*F*). **G.** Endpoint-collected KPC-2138-R tumors were analyzed by immunofluorescent staining for peIF4E, Myc, and cleaved caspase-3 (cC3). Tumors were also co-stained with CK19. Scale bar, 75 µm. The number of positive cells was analyzed using ImageJ. One-way ANOVA, followed by Tukey’s multiple comparison tests. *, p<0.05 **, p<0.01 ****, p<0.0001 ns, non-significant.

As in previous in vitro systems, while OTX015 was ineffective at inducing apoptosis, adding eFT508 significantly increased cell death (**Fig. 5D** and **Supplemental Fig. S3C**). Notably, the combination of OTX015 and eFT508 was more effective at suppressing the growth of the resistant tumors *in vivo* compared to monotherapies (**Figs. 5E and 5F** and **Supplemental Fig. S3D** and **S3E**). Mechanistically, we found Myc levels were effectively suppressed following the combination treatment (**Figs. 5G** and **Supplemental Fig. S3F**), accompanied by robust tumor cell death in both resistant tumor models (**Figs. 5G** and **Supplemental Fig. S3F**).

## Discussion

Given its critical role in cancer, there has been a longstanding interest in targeting Myc. One such approach to targeting Myc is BET inhibitors that were initially designed to suppress *Myc* mRNA transcription (*13–16*). However, cancer cells can maintain Myc expression levels above a survival threshold via non-transcriptional pathways (*25, 31, 32*). In this work, we provide evidence that PDAC cells rely on MNK-mediated mRNA translation to maintain Myc expression. Importantly, we show that simultaneous blockade of transcriptional and translational programs using a combination of BET and MNK inhibitors can achieve the Myc suppression needed for tumor cell death.

The MNK family comprises two members, Mnk1 and Mnk2, which are the only known physiological kinases responsible for eIF4E phosphorylation (*20*). We show that PDAC cells deficient in Mnk2, but not Mnk1, are more susceptible to BET inhibitor-induced cell death *in vitro* and *in vivo*. We show that Mnk2- but not Mnk1-deficient cells exhibit lower levels of phosphorylated eIF4E than control cells. Our findings agree with previous observations in a colorectal cancer model where Mnk2 was primarily responsible for eIF4E phosphorylation (*33*). Notably, Mnk2 provides a continuous, steady-state translational signaling, while Mnk1 activity is induced by external stimuli, such as growth factors, cytokines, and cellular stress (*20*). Our data suggest that pancreatic tumors are uniquely dependent on Mnk2, relying on this constitutive baseline eIF4E activity to maintain Myc protein levels when its transcription is suppressed by BET inhibitors. In this context, Mnk1 appears largely dispensable, whereas Mnk2 acts as the critical regulator of a translational compensatory mechanism that must be inhibited to achieve full oncogenic suppression. Importantly, Myc siRNA titration and rescue experiments demonstrate that Myc depletion is required for the apoptotic synergy between Mnk2 loss and BET inhibition.

To evaluate the translational potential of our findings, we employed the spontaneous KPC mouse model. We show that combining BET and MNK inhibitors was more effective at inducing tumor cell death, accompanied by reduced Myc levels. Our finding aligns with a previous report in a colorectal cancer model, in which dual targeting of mTORC1 and the Mnk-eIF4E axis was required to achieve sufficient Myc suppression and full inhibition of KRAS-driven tumorigenesis (*33*). However, unlike in the colorectal cancer model, we did not observe a reduction in global protein synthesis following Mnk knockdown (data not shown), which is more consistent with a growing body of evidence indicating that Mnk activity is largely dispensable for global translation. Instead, we propose that the synergy observed with the combination of BET and MNK inhibitors arises from the selective translational inhibition of a subset of oncogenic transcripts. In both the Knight *et al.* study and our own, Myc emerged as the primary target of this translational regulation.

Finally, we also explored the combination of BET and MNK inhibitors in preclinical models of daraxonrasib-resistant PDAC. Myc amplification was identified in clinical samples from patients who relapsed on RAS inhibitor treatment (*11, 12*). We recently reported that PDAC cells with acquired resistance to KRASG12D-specific inhibitors display a shift in their epigenetic landscape, characterized by increased dependency on BET proteins for transcription of pro-survival genes (*34*). Notably, while single-agent BET inhibition was sufficient to overcome resistance to mutant-selective KRASG12D inhibition (*34*), pan-RAS inhibitor-resistant tumors required combined BET and MNK blockade. These data suggest that pancreatic cancer cells adapt differently to different RAS-targeting modalities, with pan-RAS-resistant tumors exhibiting a unique dependence on Mnk-mediated protein synthesis.

Our study has several limitations. First, although syngeneic KPC models and autochthonous KPC mice provides in vivo validation of our in vitro findings, additional validation in human patient-derived xenograft models or patient-derived organoids is needed to assess the translational relevance of these observations. Second, future in vivo studies should determine the extent to which ectopic Myc expression attenuates the antitumor efficacy of combined BET and MNK inhibition.

In summary, we identify Mnk2 as a critical regulator of Myc translation and demonstrate that its loss creates a therapeutic vulnerability to BET inhibition. Given the excellent safety profiles of MNK inhibitors under investigation, the combination of BET and MNK inhibitors warrants further investigation, particularly in tumors with acquired resistance to pan-RAS inhibitors.

## Materials and Methods

### Study design

The primary objective of this study was to evaluate the therapeutic efficacy of targeting Myc, using a combination of BET and MNK inhibitors, in preclinical models of PDAC, including RAS inhibitor-resistant models. All *in vitro* experiments were conducted at least three times in multiple murine KPC PDAC cell lines engineered via CRISPR-Cas9 (*Mnk1-* and *Mnk2-*), siRNA titration, and lentiviral HA-Myc rescue. For *in vivo* subcutaneous studies, 4-5 mice bearing bilateral flank tumors (n=8-10 tumors) were used per treatment group. Tumor-bearing mice were randomized for various treatments when tumors reached 100-150 mm**^3^** by caliper measurement. For autochthonous KPC (*LSL-<u>K</u>ras**^G12D/+^**/LSL-Tr<u>p</u>53**^R172H/+^**/Pdx-1-<u>C</u>re*) studies, 12- to 14-week-old mice underwent a 1-week cerulein synchronization protocol followed by a 2-week recovery period to minimize baseline histological heterogeneity before random assignment to treatment groups. Immunofluorescence and histological quantifications were performed across at least five non-overlapping fields per tumor section using standardized ImageJ thresholds.

### Cell culture and generation of KPC-R cell lines

KPC-2138 and KPC-3213 cell lines were derived from PDAC tumors developing in the KPC (*LSL-<u>K</u>ras**^G12D/+^**/LSL-Tr<u>p</u>53**^R172H/+^**/Pdx-1-<u>C</u>re*) mouse model in the C57BL/6J background (*35*). KPC-344 cell line, also derived in the KPC mouse model, was provided by Sam Grimaldo (University of Illinois). All cell lines were cultured in DMEM supplemented with 10% Fetal Bovine Serum (FBS) and antibiotics (100 U/mL Penicillin and 100 µg/mL Streptomycin). Treatments with BET inhibitors were conducted under serum-free conditions to minimize growth factor-induced Mnk1 activity. To generate RMC-6236-resistant PDAC cells (2138-R, 3213-R), KPC-2138 and KPC-3213 cells were cultured in increasing doses of RMC-6236 until stable clones were established and able to proliferate in the presence of 1 µM RMC-6236.

### Generation of Mnk1- and Mnk2-knockdown clones

Targeted gene knockouts of Mnk1 and Mnk2 were carried out using the Dharmacon Edit-R All-in-one lentiviral sgRNA platform using pAIOsgRNA mCMV vector. The following target sequences were utilized: *Mnk1*: GTGCTGTGAACCTACAGAGT, *Mnk2*: GTGTTGAGAAGATGCGTGG. To generate lentiviral particles, HEK293T cells were co-transfected with the pAIOsgRNA transfer vector, the packaging plasmid psPAX2, and the envelope plasmid pMD2.G using Lipfectamine 3000. Viral supernatants were harvested at 48- and 72-hours post-transfection and filtered through 0.45 µm filters. Cancer cells, grown to 50-70% confluence, were transduced with the resulting lentiviral particles using Transdux Max according to manufacturer’s instructions. The medium was replaced with fresh growth medium after 24 hours. 48 hours post-transduction, cells were selected with puromycin based on predetermined cell-specific kill curves.

### Cell death assays

Cells were collected, washed with ice-cold PBS, and stained with an Annexin V and PI kit for 15 minutes at room temperature per manufacturer’s instructions (BD Biosciences). Cells were analyzed on a ThermoFisher Attune NxT Flow Cytometer, gating exclusively on cells within acceptable FSC/SSC parameters. All samples were compared to unstained and single-stained controls. At least 30,000 cells per treatment condition were collected for analysis.

### Chemicals

JQ1, OTX015, and eFT508 were all purchased from MedChemExpress, and RMC-6236 was purchased from Selleckchem. All drugs were dissolved in DMSO for in *vitro* and *in vivo* studies. For *in vivo* administration, vehicle control DMSO, OTX015, and eFT508 were diluted in sterile 10% β-cyclodextrin.

### siRNA-mediated gene knockdown

SMARTPool ON-TARGETplus mouse siRNAs targeting *Myc* (NM_001177352, NM_001177353, NM_001177354, NM_010849), *Hmga2* (NM_001347170, NM_010441), and *Fosl1*

(NM_010235) were obtained from Dharmacon (Thermo Fisher Scientific). Cells were transfected with increasing doses of siRNAs, as specified in the figures and figure legends, using RNAimax reagent (Thermo Fisher Scientific) according to the manufacturer’s instructions. Transfected cells were collected after 24 hours for evaluation of knockdown efficiency and apoptosis.

### Myc overexpression and selection

To generate Myc-overexpressing clones, lentiviral particles were first produced using the lentiviral transfer vector pLEX Myc-HA (Addgene, #229499) and Lenti-X Packaging Single Shots (VSV-G) (Takara Bio) according to the manufacturer’s protocol. Viral supernatants were harvested 48 hours after transfection and used to transduce Mnk2-deficient KPC-2138 cells in the presence of TransDux MAX per the manufacturer’s instructions. After 48 hours of incubation, cells were selected in hygromycin based on predetermined cell-specific kill curves. Clones obtained after one week were expanded and screened for the HA epitope tag by western blotting. Positive clones were selected for downstream rescue experiments.

### Quantitative PCR analysis

Quantitative gene expression was performed with gene-specific TaqMan probes, TaqMan Universal PCR Master Mix, and the CFX Connect Real-Time PCR System from Bio-Rad. The data were then quantified with the comparative Ct method for relative gene expression. GAPDH was used as the housekeeping control.

### Animal studies

CRISPR clones (KPC-2138 cells: Ctrl, Mnk1-, Mnk2-, 25 x 10**^3^**; KPC-344 cells: Ctrl, Mnk1-, and Mnk2-, 100 x 10**^3^**) were injected under the skin into the flanks of 6-8-week-old C57BL/6J. When tumors achieved an approximate volume of ∼100-150 mm^3^, tumor-bearing mice were randomized and treated with vehicle control DMSO or JQ1 (50 mg/kg, daily). For studies using RMC-6236-resistant tumors, KPC-2138-R (150 x 10**^3^**) and KPC-3213-R (100 x 10**^3^**) were implanted subcutaneously in 6-8-week-old C57BL/6J. Subsequently, tumor-bearing mice were randomized to receive vehicle control (DMSO), OTX015 (25 mg/kg, daily), eFT508 (1 mg/kg, daily), or the combination of OTX015 and eFT508. Tumor volume was calculated using the formula V = (W**^2^** × L)/2 where V is tumor volume, W is tumor width, and L is tumor length by caliper measurement. At the study endpoint, tumor-bearing mice were euthanized by CO**_2_** inhalation and cervical dislocation, and the tumors were excised and processed for downstream applications. For studies with KPC mice, 12–14-week-old KPC mice were treated daily with cerulein (250 µg/kg) for one week (*36*). After a 2-week recovery period, mice were randomized to receive DMSO, OTX015 (25 mg/kg, daily), eFT508 (1 mg/kg, daily), or the combination of OTX015 and eFT508 for three weeks. Mice were then euthanized by CO**_2_** inhalation and cervical dislocation, and the pancreata were collected for downstream analysis.

### Immunoblotting

Whole-cell extracts of cultured cells were prepared in radioimmunoprecipitation (RIPA) lysis buffer supplemented with phosphatase and protease inhibitors (Calbiochem). Protein concentration was determined by the bicinchoninic acid assay (BCA) (ThermoFisher) and separated by the SDS-PAGE technique. The following antibodies were used at the dilution recommended by the manufacturers: Mnk1 (#2195, Cell Signaling), HSP90 (sc-7940, Santa Cruz Biotechnology), eIF4E**^S209^** (ab76256, Abcam), Myc (ab32072, Abcam), HA-tag (#3724, Cell Signaling), pERK1/2 (#9101, Cell Signaling), total ERK (#9102, Cell Signaling), Gapdh (MAB374, EMD Millipore), Hmga2 (#8179, Cell Signaling), Fosl1 (ab252421, Abcam), eIF4E (#2067, Cell Signaling). Secondary anti-mouse IgG (A4416) and anti-rabbit IgG (A6667) antibodies were purchased from Sigma-Aldrich and used at a 1:4000 dilution. Following incubation with SuperSignal West Pico PLUS (ThermoFisher), images of blots were acquired on a Bio-Rad ChemiDoc Imager. Of note, commercial antibodies for endogenous murine Mnk2 are not available.

### Immunofluorescence staining

For tumor specimens, antigen retrieval was carried out as previously described using pH 6.0 citrate buffer (*25, 37*). After antigen retrieval, sections were incubated with 10% normal goat serum (Agilent) for 20 minutes at room temperature, followed by incubation with 1% BSA/PBS buffer for 1 hour at room temperature. The sections were incubated with the following primary antibodies depending on specific experiments: p-eIF4E (1:500, ab76256, Abcam), Myc (1:300, ab32072, Abcam), cleaved caspase-3 (1:1000, #9664, Cell Signaling), Ki67 (1:1000, #15580, Abcam). In addition, tumors were also co-stained with either cytokeratin 19 (CK19, 1:200, DSHB) or cytokeratin 8 (CK8, 1:200, DSHB) in 1% BSA/PBS overnight at 4**°**C. Secondary Alexa Fluor 488 and Alexa 647 antibodies (ThermoFisher) were used at 1:400-1:1000 dilution factor. DAPI was used to counterstain the nuclei. Final pictures, taken on an EVOS**^TM^** M7000 microscope, were quantified using ImageJ. At least 5 different regions were taken per section for final quantification.

### Statistical Analysis

Error bars represent the standard error of the mean (SEM) or standard deviation (SD), as specified. The values for n, p, and the specific statistical test performed for each experiment (paired/unpaired t-tests, one-way and two-way ANOVA tests, multiple comparison tests) are specified in figure legends. All statistical analyses were done using GraphPad. A p<0.05 value was considered significant.

## Study Approval

All animal work and procedures were approved by the Northwestern University Institutional Animal Care and Use Committee. In addition, all animal experiments were performed in accordance with relevant guidelines and regulations.

## Acknowledgments

This work was supported by the NIH/NCI grant R01CA265997 (to H.G. Munshi) and the NIH/NCI training grant T32CA268935 (to A.M. Marinelarena). Parts of this work were performed at the Robert H. Lurie Comprehensive Cancer Center Pathology Core at Northwestern University, which is supported by the NCI CCSG P30 CA060553 awarded to the Robert H. Lurie Comprehensive Cancer Center.

## Notes

### Competing Interest Statement

The authors have declared no competing interest.

