## Supplemental Figs. S1-S3 for "Effective targeting of Myc in pancreatic cancer with the combination of BET and MNK inhibitors"

**One-Sentence Summary:** Co-targeting MNK2 and BET lowers Myc survival threshold to induce apoptosis in PDAC

Thao D. Pham^1,2*,^†, Jeffrey H. Becker^1^, Apurba Majumder^1^, Ben Ponvilawan^1^, Christina Spaulding^1^, Dominik Nahotko^1^, Elspeth M. Beauchamp^1,2^, Alejandra M. Marinelarena^1^, Leonidas C. Platanias^1,2^, Hidayatullah G. Munshi^1,2*^

^1^Division of Hematology-Oncology, Department of Medicine, Feinberg School of Medicine, Northwestern University, Chicago, IL, USA

^2^The Robert H. Lurie Comprehensive Cancer Center, Chicago, IL, USA

*Corresponding authors: Thao D. Pham (thao.pham@northwestern.edu) and Hidayatullah G. Munshi (h-munshi@northwestern.edu)

†Contact author

**Supplemental Data**

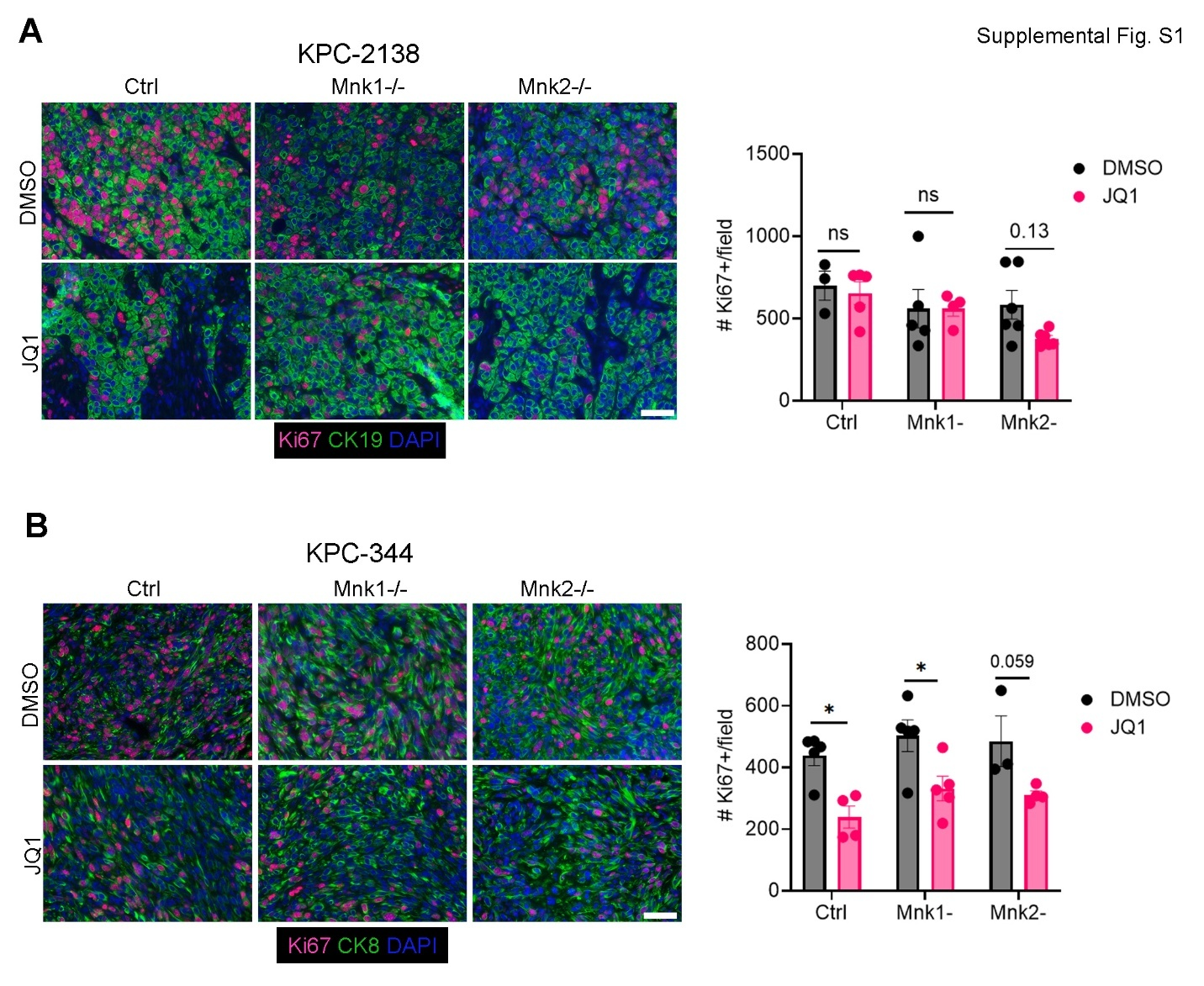

**Supplemental Fig. S1. BET inhibitor JQ1 has a modest effect on tumor cell proliferation.** Tumors established from different KPC-2138 (***A***) and KPC-344 (***B***) CRISPR clones (Ctrl, Mnk1-, and Mnk2-) were treated with either DMSO or JQ1 as described in Fig. 1. At endpoint, tumors were stained for Ki67 and cytokeratin 19 (CK19) or cytokeratin 8 (CK8). Tumors were counterstained with DAPI. Scale bar, 75 µm. The number of positive cells was quantified using ImageJ. Two-way ANOVA, followed by Tukey’s multiple comparison tests. *, p<0.05 ns, non-significant.

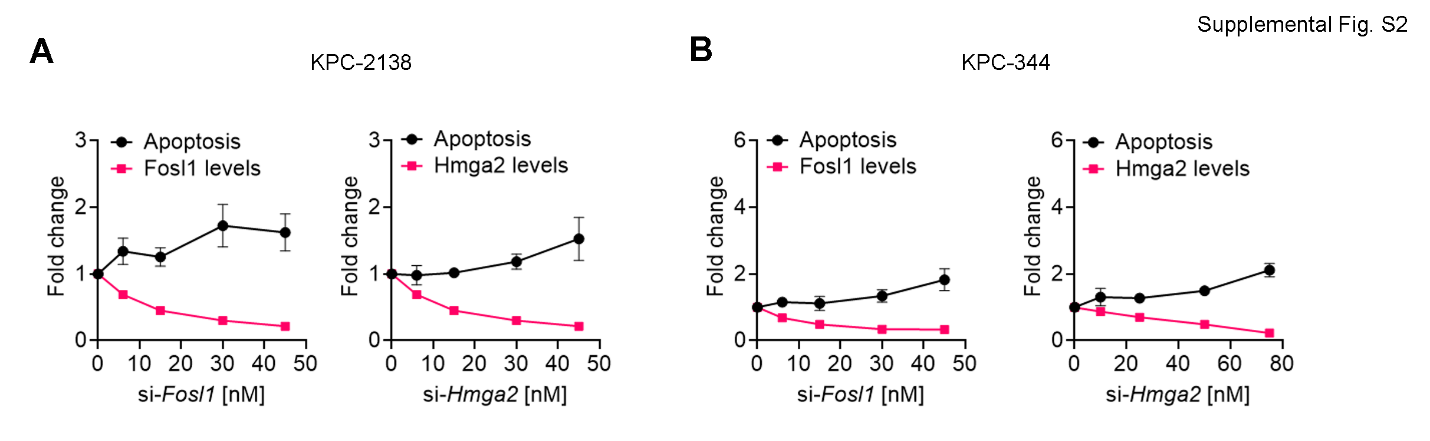

**Supplemental Fig. S2.** **Loss of either Fosl1 or Hmga2 does not confer significant cell death in pancreatic cancer cells.** KPC-2138 (***A***) and KPC-344 (***B***) cells were transfected with increasing doses of *either Fosl1 or Hmga2* siRNAs. After 24 hours, their transcript levels were measured by qRT-PCR, and cell death was evaluated by Annexin V/PI staining. Error bars ± SEM. One-way ANOVA, followed by Tukey’s multiple comparison tests. ns, non-significant.

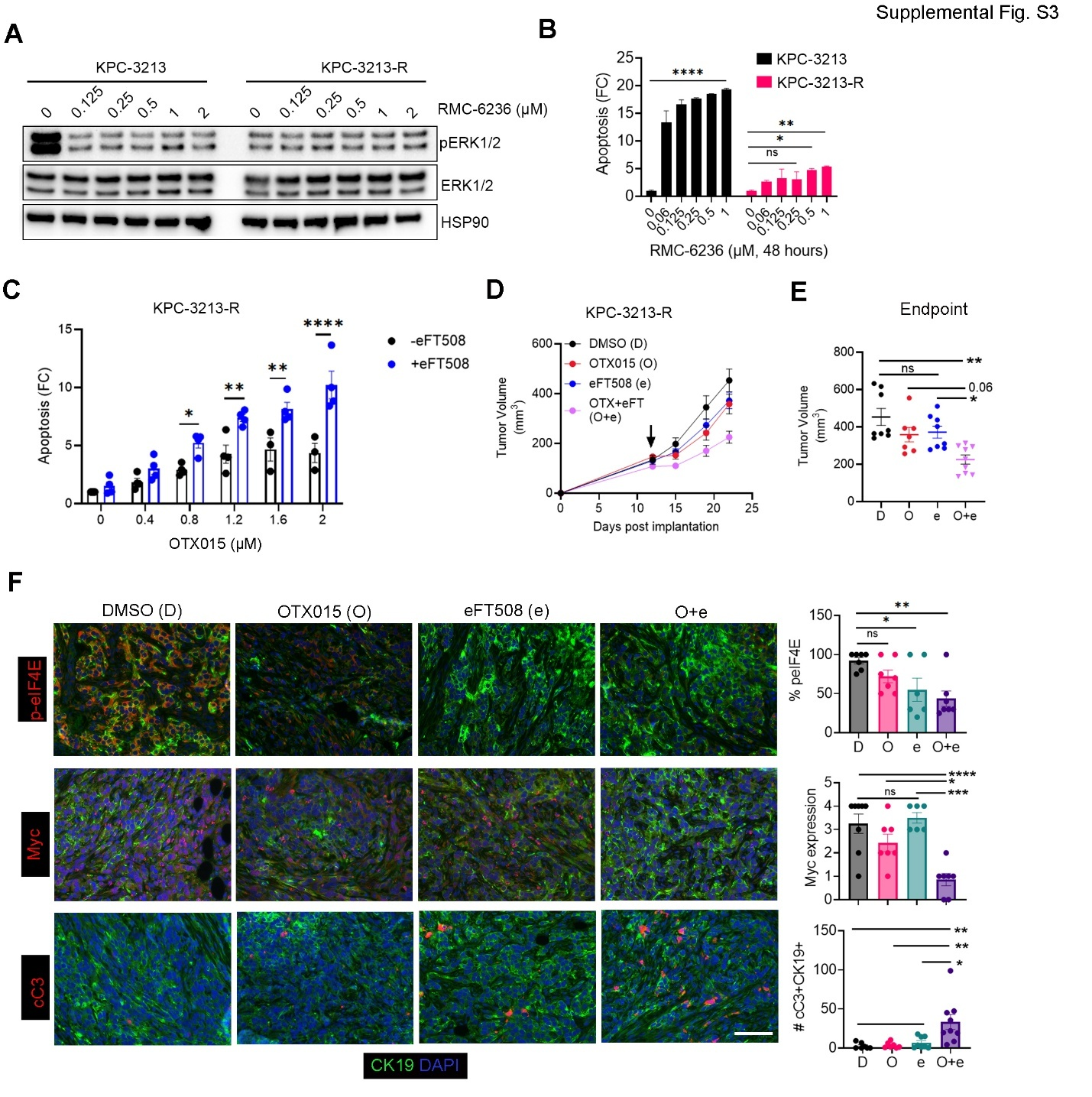

**Supplemental Fig. S3. Combination of eFT508 and OTX015 suppresses Myc levels and controls tumor growth in RMC-6236-resistant PDAC cells. A, B.** Parental (KPC-3213) and the corresponding RMC-resistant cells (KPC-3213-R) were treated with increasing doses of RMC-6236. After 48 hours, cells were collected and analyzed for pERK expression levels by western blotting (*A*) or cell death by Annexin V/PI staining (*B*). Cell death was normalized to the vehicle-treated cells. Error bars ± SD. Data are representative of at least three biological replicates. One-way ANOVA, followed by Tukey’s multiple comparison tests. *, p<0.05 **, p<0.01 ****, p<0.0001 ns, non-significant. **C.** Resistant cells KPC-3213-R were treated with increasing doses of OTX015 in the presence of eFT508 (0.1 µM) for 24 hours. Cell death was evaluated by Annexin V/PI staining. Error bars ± SEM. Two-way ANOVA, followed by multiple comparison tests. *, p<0.05 **, p<0.01 ****, p<0.0001. **D-E.** Tumors established from KPC-3213-R cells were treated with vehicle control (DMSO, D), OTX015 (25 mg/kg, daily, O), eFT508 (1 mg/kg, daily, e), or the combination of OTX015 and eFT508 (O+e). Tumor size was measured 2-3 times/week by caliper, and tumor volume was calculated using the formula V = (W**^2^** × L)/2. Error bars ± SEM from 8-10 tumors. Two-way ANOVA (*D*). Tumor volume at endpoint was evaluated. One-way ANOVA, followed by Tukey’s multiple comparison tests. *, p<0.05 **, p<0.01 ns, non-significant (*E*). **F.** Endpoint-collected KPC-3213-R tumors were analyzed by immunofluorescent staining for peIF4E, Myc, and cleaved caspase-3 (cC3). Tumors were also co-stained with CK19. Scale bar, 75 µm. The number of positive cells was analyzed using ImageJ. One-way ANOVA, followed by Tukey’s multiple comparison tests. *, p<0.05 **, p<0.01 ***,p<0.001 ****, p<0.0001 ns, non-significant.
